# Autonomic Neural Performance Index Estimation using Cardiovascular, Respiratory and Behavioral Recordings

**DOI:** 10.64898/2026.12.02.770767

**Authors:** Sanjib Ghosh, Snehasis Mukherjee, Maulesh Gadani, Prasun Kumar Roy

## Abstract

Going to any space mission each astronauts suffers various types of health issues from takeoff to landing. To monitor their health, stress in a long interval time for defining the astronaut is in observation state or not, is a crucial task. We proposed a method to define the states of an astronaut using Cardiovascular, Respiratory and Behavioral recordings. We proposed a system which continuously collecting physiological signals and gives an alert to the space station to observe the astronaut. We collected the proposed 3 physiological signals such as ECG, EEG and Respiratory from NASA Flight crew non labeled dataset in 5 sec time window and estimate fused entropy and divided clusters which used as a backend logic of the web-based application which gives an alert sounds when it predicts observing cluster. To design the overall system, we proposed a dynamic DBSCAN algorithm to divide optimal clusters which defines the astronaut is in observing state or not. After Testing on 18 different data, we got an optimal result with validation. The proposed system and the algorithm contribute on unlabeled data to divides optimal clusters without any physiological validation.

## 1. Introduction

Successfully finishing a space mission requires an astronaut to maintain a healthy and fit physiological condition, because change in health may affect their ability to focus on the mission and spoil the mission objectives. While immediate medical assistance is available on Earth but astronauts operating outside the Earth’s gravitational environment and face different physiological challenges. On Earth gravity pulls blood and body fluids toward the lower part of the body, whereas in microgravity, blood and body fluids shift toward the chest and head, which is known as cephalad fluid shift. This irregular distribution of body fluids can lead to cardiovascular adaptation and changes in heart rate and other physiological parameters. Therefore, continuous monitoring of astronaut’s physiological conditions is important during a mission.

NASA already investigated this problem by developing a Lifeguard system and CPOD (Crew Physiological Observation System) which is a wearable physiological monitoring system capable of continuously recording multiple physiological parameters and transfer data to base [1]. The system also provides basic device level alarms when high heart rate, low SPO_2_ occurs and low battery and sensor disconnected. The system focuses on data acquisition, recording, transmission and parameter level monitoring. To address this aspect, our proposed idea introduces entropy-based analysis of multi-modal physiological signals.

In our approach ECG, EEG, and Respiratory signals are processed individually and their entropy are combined to derive a multi-modal physiological state indicator. The proposed three signals carry out three different inside organs activity like ECG signals comes from heart, EEG signals comes from Brain and Respiratory signal comes from Breathing. Now these signals flow via Neurons which is the element of the peripheral nervous system. Again, under peripheral nervous system there is Autonomic nervous system which regulates the internal organs activity such as heart rate, breathing, automatically in the background (Figure 1). Now whenever we feel high stress or not in stable position our heart rate becomes high and breathing also becomes fast. This automatic internal organ activity changes, we measure using physiological signals. To identify the overall state for our proposed system, we collected ECG, which is the heart rate signal, EEG which is the brain signal and Respiratory is the breathing signal.

**Figure 1:**
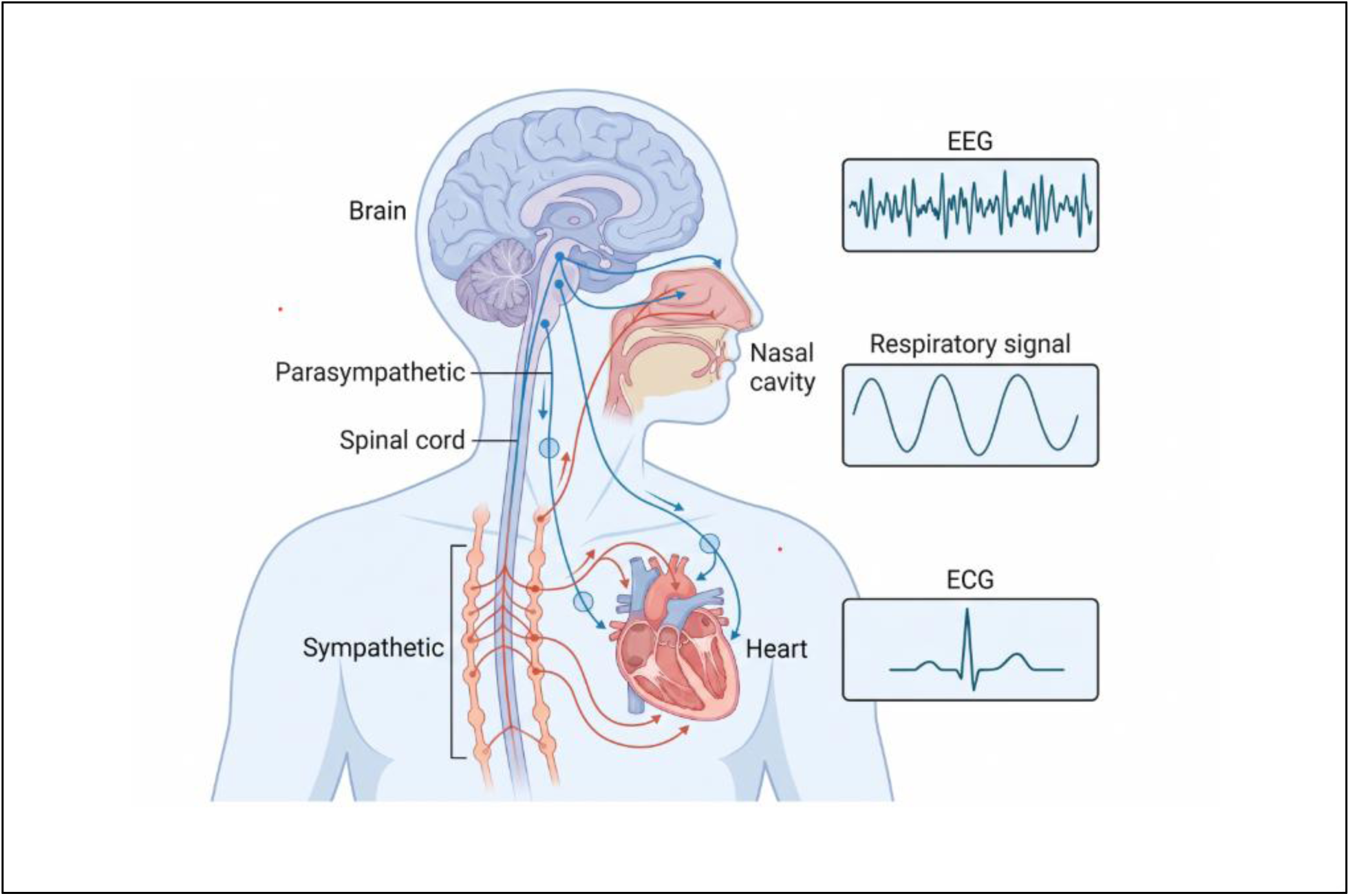
Autonomic Nervous System and Physiological Signal.

Entropy is used to estimate the spectral complexity of physiological signals and store the irregularity of the proposed signals. Each individual signals Shannon entropy is estimated to observe the pattern of each signal. Now lower entropy means power concentrated in the fewer frequency i.e. the physiological signal is more regular pattern. On other hand high entropy means the power spread across many frequencies [2].

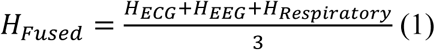

Unlike classify the state based on one physiological signal’s entropy value, we fused each signal’s entropy via average equation 1 where *H_ECG_*, *H_EEG_*, *H_Respiratory_* are the individual entropy of each physiological signal. Unlike taking the max value among three signals, we take average value because inside the fused signal all three physiological signal’s value presents equally.

Although several clustering techniques have been established for data analysis, their application to specific objective of multimodal physiological state monitoring requires further investigation. In this study we used three clustering approaches including traditional K Means, Standard DBSCAN and a proposed Dynamic DBSCAN algorithm. Unlike traditional approaches Dynamic DBSCAN introduces a dynamic parameter selection mechanism to determine suitable DBSCAN parameters in an iterative way. The performance of the proposed approach is examined in comparison with traditional clustering techniques.

Based on the estimated state, the system determines whether the astronaut is within a stable region or a concerning region. When the estimated indicator crosses the defined threshold, the system generates the alert sound. Based on this concept, we developed an initial software-based prototype which takes physiological signals, calculate their entropy, estimate the combined state and generates an alarm. The proposed system is therefore intended not only to monitor physiological signals but also provide warning alert during space mission.

## 2. Method

The proposed system was developed to estimate the continuous health state of any astronaut for the mission. To establish a proper health monitor system, we collected data from NASA open access dataset namely “NASA Flight Crew Physiological Data for Crew State Monitoring.” ECG, EEG, Respiratory signal was extracted from the open access NASA dataset and passed them into a preprocessed methods for balancing their bandwidth and made them perfect for training data. The overall preprocessed physiological signal was used to estimate the entropy values of each one and fused them with 5 second time window. The 5 second simulated fused entropy was used as a training data of clustering algorithm. The fused entropy training dataset was tested on varies clustering algorithm whereas the dynamic DBSCAN algorithm divided the cluster perfectly. The proposed dynamic DBSCAN divides the fused entropy into 2 clusters where we consider cluster 0 as a not observing astronauts and cluster 1 as an observing astronaut. This state label was decided via some pattern recognized experiments which showed fused entropy value 0.32 to 0.55 is not observing state. To show the proposed system as a prototype a web-based application was build where frontend and backend was connected via Flask. The system works when any user uploads the recorded proposed physiological signals as input it will generates an alarm if the estimated fused entropy falls into the observing cluster.

### 2.1. Dataset Description

The NASA open-source dataset namely “Flight Crew Physiological Data for Crew Monitoring” was considered for developing the proposed system. The CSV (Coma separated values) format-based dataset consists of 26 subjects with various physiological signals, time and cognitive label. Each subject contains four CSV file with their corresponding cognitive state like CA (Channelized Attention state file), DA(Diverted Attention file), SS(Surprised State file) and LOFT (Line Oriented Flight Training) file. The CA is the cognitive state of being focused on one task to the exclusion of all others such as the subjects play an engaging puzzle-based video game. The DA is the cognitive state of having one’s attention diverted by actions or thought processes associated with a decision such as the subject perform a display monitoring task and periodically, a math problem showed up which had to solved before returning to the monitoring task. The startle / Surprise is a cognitive state where the subjects watch movie clips with jump scares. According to the NASA description, in a LOFT environment which contains flight take off, flight, landing, they estimated all cognitive states. We considered this dataset because it measured all the real people’s physiological signal with time window with proper simulated flight environment. Based on the dataset description the sample rate was 256 Hz, and each cognitive file have baseline with their corresponding state.

Table 1 represents the event and their corresponding cognitive state name which is mentioned in the NASA open – source data portal.

**Table 1:** Events and their corresponding States.

| Event | State Name |
|---|---|
| 0 | Baseline |
| 1 | Surprise State |
| 2 | Channelized Attention State |
| 3 | Treated as 0 |
| 4 | Treated as 0 |
| 5 | Diverted Attention State |

### 2.2. Physiological Signal Extraction and Preprocessing

#### 2.2.1. Extraction of Physiological Signal

We consider only three physiological signals from the proposed dataset which are Electrocardiogram, Electroencephalogram, Respiratory signals. As our proposed health monitor system classify the state of the health of the astronauts, we took cardiovascular, respiratory and behavioral signals from the dataset. Each datafile has different time interval with same sampling frequency 256 Hz and some baseline state [Table1] and their individual corresponding state. All baseline signal state which denoted as 0 [Table1] extracted from the CA, DA, SS file and made one merged baseline file for each subject. Similarly, from the LOFT file baseline state data was separated and made baseline dataset. The Rest other state was combined and made a separate combined dataset which consists of CA, DA, SS cognitive state [Table1].Similarly we did this for LOFT dataset also. We considered 5 second time window for each subject’s datafile and extracted ECG, EEG, Respiratory from Baseline data file, combined data file and LOFT data file separately.

#### 2.2.2. Preprocessing Methods of Physiological signals

The collected raw 5 second window based 3 proposed signals were passed into a preprocessing pipeline before estimating the fused entropy values. The raw signals have lots of noise and artifacts which gives wrong information, for that we proposed a preprocessing pipeline methods to convert the raw data into perfect training format. The main preprocessing steps were removal of null values, DC offset removal, band-pass filtering, and amplitude normalization. These steps were applied separately to the ECG, EEG, Respiratory signals.

##### 2.2.2.1. Null value Removal

The raw signals were checked for null or missing values. These values were removed before further processing because missing values can create errors during entropy calculation.

##### 2.2.2.2. DC Offset Removal

The mean value of each physiological signal was calculated and subtracted from the original physiological signal.

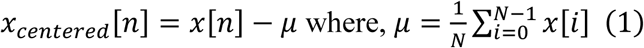

Equation 1 was to estimate the DC offset where

**x**[**n**]: Each individual sample or data point in your original signal.

(*N*): The total number of samples in the signal.

(*μ*):The average value of all samples.

**x_centered_**[**n**]: The resulting zero-mean signal, where the new average is 0.

##### 2.2.2.3 Band-Pass Filtering

A bandpass filter was applied to each signal to remove unwanted low-frequency and high-frequency components. Since ECG, EEG, and Respiratory signals have different useful frequency ranges, different cut-off frequencies were used for each signal [3], [4].

We took some low-cut and high-cut range which is defined Table2 to preserve the true relative amplitudes of ECG waves, EEG spectral power bands, and respiratory peaks.

**Table 2:** Bandpass of proposed Physiological signals (Low cut and High-cut Range).

| Physiological Signal Name | Low-Cut | High-Cut |
|---|---|---|
| ECG | 0.5 | 40 |
| EEG | 0.5 | 45 |
| Respiratory | 0.05 | 2 |

##### 2.2.2.4. Preprocessed and Raw Signal Visualization

Before using the preprocessing pipeline, Figure 2 represents the raw physiological signals where 5 second time window was taken with 256 Hz samplaning frequency. Figure2 shows the raw signal have full of noise which effects on the outcome because multimodal fusion approach was used. If raw signal was used then the extra noise will added everytime.

**Figure 2:**
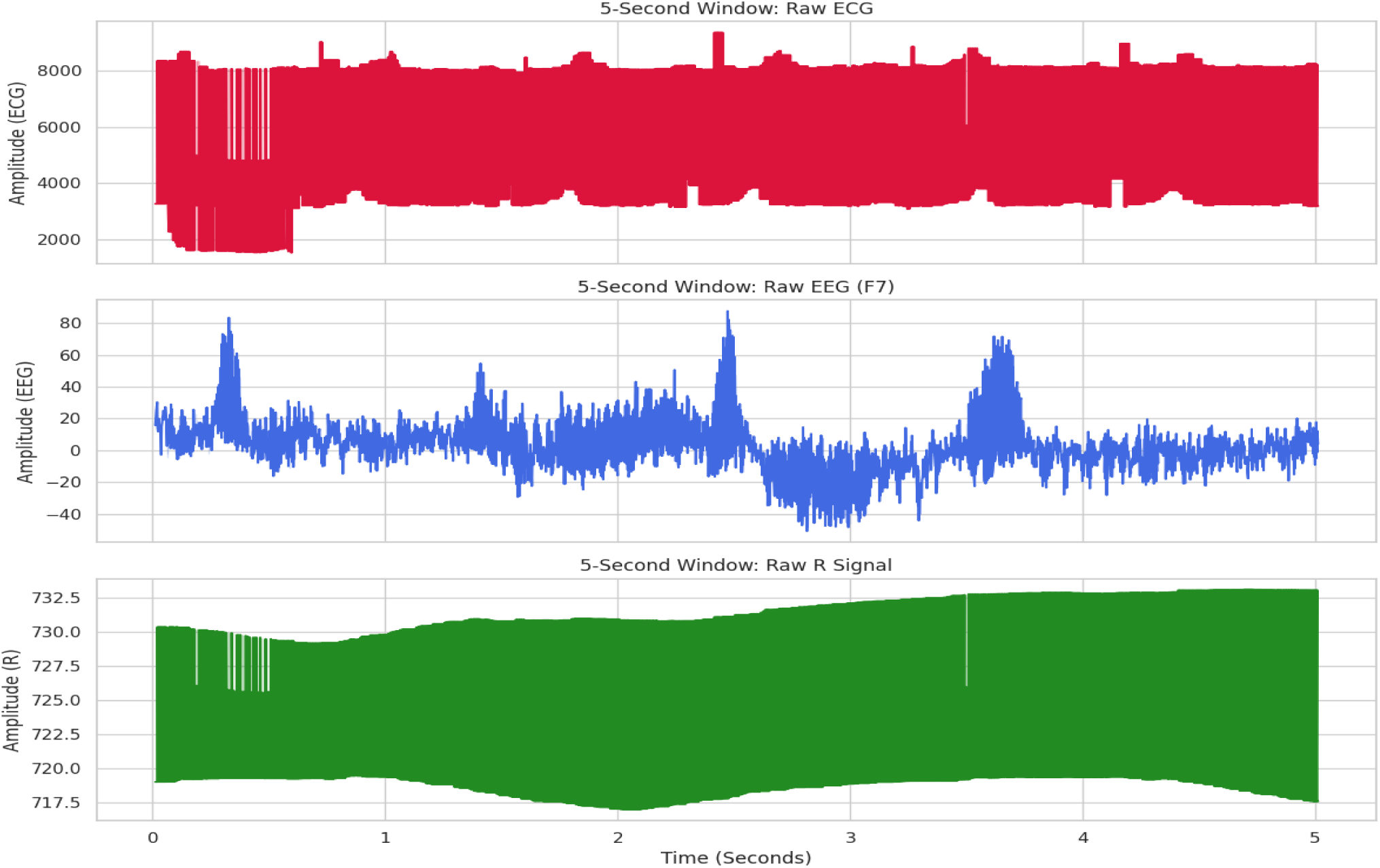
Physiological Raw Signal visulization where x axis represents the time and y axis represents the amplitude.

To reduce this problem the proposed preprocessed techniques (2.2.2) were used. After using all the techniques the signals were ready for fusion. Figure 3 shows the difference between raw signals where time window is 5 second and sampaling frequency is 256 Hz.

**Figure 3:**
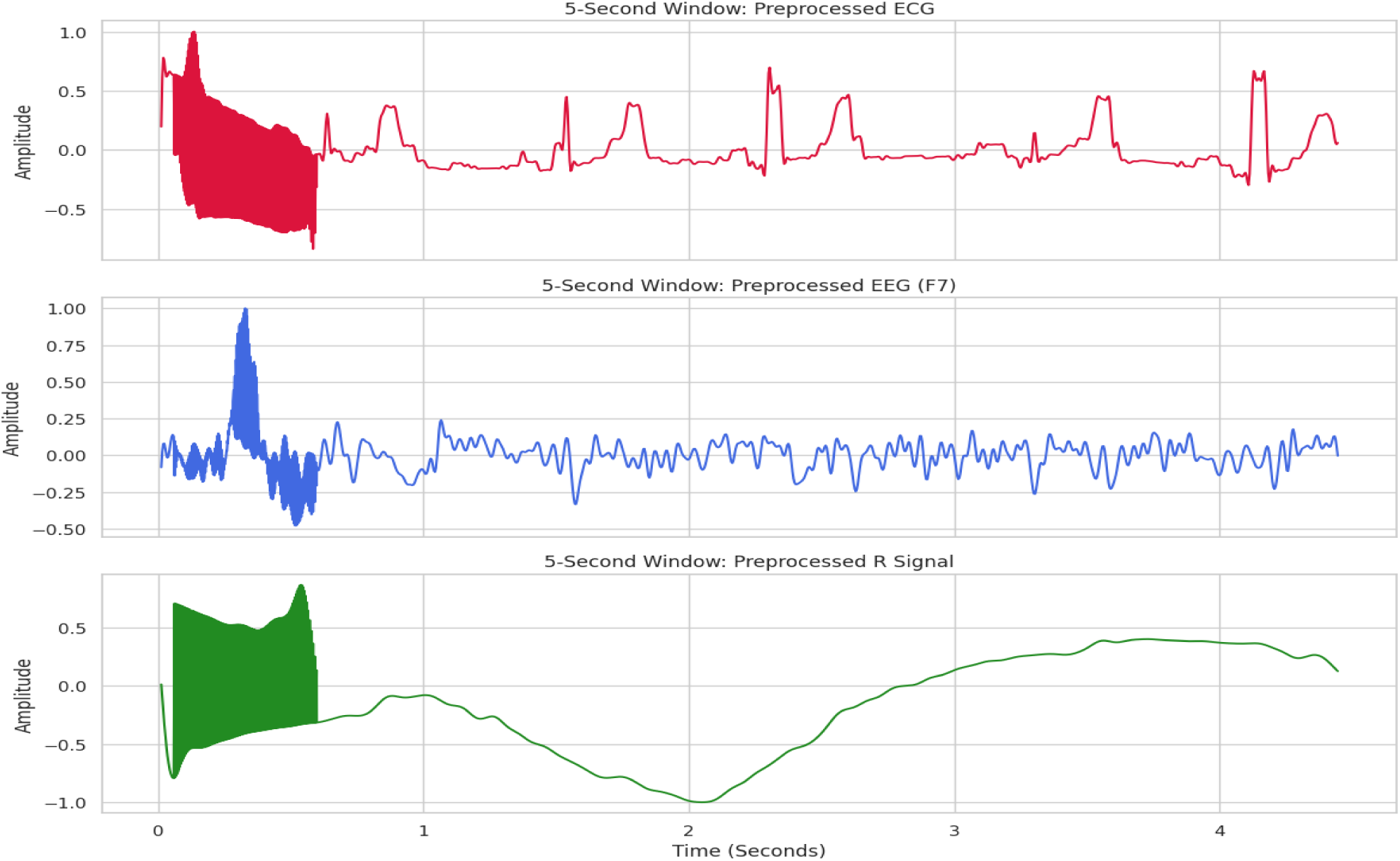
Preprocessed Physiological signal where x axis represents time and y axis represents amplitude.

### 2.3 Shannon Entropy Estimation

The preprocessed physiological signals were used to estimate the individual Shannon entropy and calculate fused entropy. For each dataset (2.1) with 5 second time window fused Shannon entropy was calculated. The preprocessed ECG, EEG and Respiratory signals were used to convert into frequency domain using Fast Fourier Transformer from time domain.

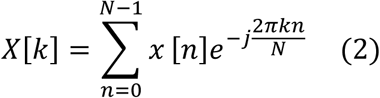

Equation 2 is used to estimate the frequency of each physiological signal of each subject where

X[k]= Frequency domain representation of the signal
X[n]= Original discrete-time signal
N= Total number of samples
n= Time-domain sample index.
K= Frequency Domain index
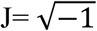

The estimated frequency which was evaluated using Equation 2 is used to calculate the power of each physiological signals using the square of magnitude of each frequency component where power spectrum represents the amount of signal power present at the different frequency components.

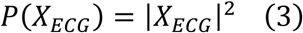

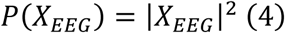

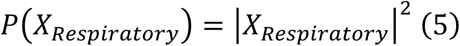

Let *X_ECG_*, *X_EEG_*, *X_respiratory_* are the frequency of ECG, EEG, Respiratory signals which is used in above Equation 3, 4, 5 respectively. The estimated power of each physiological signals was converted into probability distribution by dividing the power of each frequency component by the total power of the spectrum.

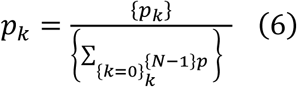

Equation 6 was used to estimate the probability distribution which indicates how the spectral power is distributed across the different frequency components. On other hand, Shannon entropy is calculated from the probability distribution Equation 6 [2].

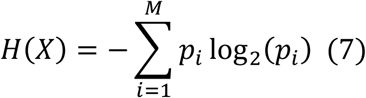

Equation 7 where: H(X)= Shannon Entropy

M= Number of possible outcomes or bins

*p_i_*= Probability of the *i^t^*ℎ outcome.

### 2.4. Multimodal Entropy Fusion

The 5 second time window based each physiological signal’s (ECG, EEG, Respiratory) entropy was fused after calculating each signal’s Shannon entropy individually. We fused the 3 different physiological signals by their average. For each 5 sec time window we got one merged signal entropy value which we called Multimodal Entropy Fusion [5].

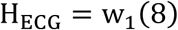

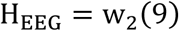

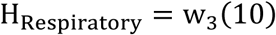

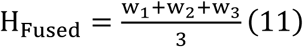

Equation 8,9,10 shows the multimodal entropy fusion where *H_EECG_*, *H_EEG_*, and *H_Respiratory_* are the entropy of ECG, EEG and Respiratory respectively. Equation 11 where we take the average of each individual signal’s entropy values. This multimodal fused signal has each physiological signal’s equal parts. This multimodal fused signal used as a feature vector in clustering model.

### 2.5. Clustering Methods for Classification

The proposed Astronaut Health monitor system gives two outputs as a result, either “Stable” or “Not Stable”. As we have no medical specific dataset we choose clustering algorithm for the classification part. The system was trained on two clustering algorithm where one algorithm is Conventional method and another one is our proposed Dynamic DBSCAN Method. We compared two results of the algorithm and choose the relevant algorithm for the backend of the system.

#### 2.5.1. Conventional K-Means Method

The traditional K means clustering algorithm divides the datapoints into specific clusters based on the centroid value. Using K-Means clustering method we trained each subject’s dataset. For 21 subject’s Baseline dataset was trained first and after that the combined dataset was trained. Similarly LOFT dataset was also trained. For each case we took 1000 iteration and for 1000 iteration the model was convergence. For selecting the number of clusters, we used elbow method to check where curve was staring to band. For each dataset 2 is the optimal cluster number.

#### 2.5.2. Proposed Dynamic DBSCAN Algorithm

The traditional DBSCAN (Density Based Spatial Clustering Application for Noise) algorithm divides the datapoints into some clusters based on the density of the dataset. Here the hyperparameter min-sample and EPS values we can take randomly. For that reason, we proposed a Dynamic DBSCAN (D-DBSCAN) algorithm where we proposed an iterative based min-sample and EPS value selector based on any dataset. Like Conventional K Means clustering, we trained on similar data with same process. The D-DBSCAN algorithm gives an optimal min-point value corresponding their EPS value.

Table 2 represents the overall steps of D_DBSCAN where we select the EPS values and min-sample based on an iterative method where nearest-neighbor algorithm was used to check the distance from each datapoint to each datapoint. For distance calculation we used Euclidean distance formula.

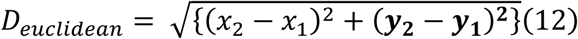

Using the equation 12 we calculated the target point to other points where (*x*_1_, *y*_1_) and (*x*_2_, *y*_2_) are 2D distance formula. Equation 12 gave each distance result from the datapoints and k nearest gave the nearest distance value with order. Based on the nearest distance value, the corresponding EPS value was estimated and trained all multimodal fused entropy training data using Table3.

**Table 3:** Algorithm D-DBSCAN.

| **Algorithm D-DBSCAN** |
|---|
| **Input:** Multimodal Fused Entropy of each dataset<br>**Output:** Cluster and Noise Percentage.<br>1. Step 0: Using nearest-neighbor algorithm find the EPS value corresponding their K value.<br>2. Step1: start the k value from 1 to n.<br>3. Step2: Compute all the EPS values with k value.<br>4. Step3: Using those EPS values check D-DBSCAN Noise percentage and Cluster number.<br>5. Step4: step3 and 4 runs till the noise percentage and cluster numbers will similar. (Previous step noise percentage- Current step Noise percentage)<br>6. Step5: End |

**Table 3:** For Different two dataset EPS value for different Metrices.

| METRICS NAME | EPS VALUE | Dataset Name |
|---|---|---|
| Euclidean Distance | 0.016016 | Baseline Dataset |
| Manhattan Distance | 0.016016 |  |
| Minkowski Distance | 0.016016 |  |
| Chebyshev Distance | 0.016016 |  |
| Squared Euclidean Distance | 0.000256512256 |  |
| METRICS NAME | EPS VALUE | Dataset Name |
| Euclidean Distance | 0.004372 | Combined Dataset ( Baseline + CA +DA+ SS) |
| Manhattan Distance | 0.004372 |  |
| Minkowski Distance | 0.004372 |  |
| Chebyshev Distance | 0.004372 |  |
| Squared Euclidean Distance | 0.000019114384 |  |

### 2.6. Web-Based Implementation

A web-based application was developed to provide a simple interface for our heath monitor system for estimating the physiological state of an astronaut from the recorded physiological signal. The application accepts physiological signal data in CSV (coma Separated values) format as an input. The backend logic of the web application implements the same processing methodology. The uploaded signal data passed through the preprocessing *2.2.2.* stage and estimate the multimodal fused entropy and using clustering method (*2.5.)*, the clusters were determined.

The User interface was developed using HTML, CSS which providing a simple platform for uploading the signal file in CSV format. The user interface consists of two interface- first one is the login and second one is the dashboard where the analysis will show. Flask was used to make bridge between frontend and backend. Whenever any input sends via frontend and it will hit the flask the backend will start and the result shows. In addition, a JavaScript based alert sound mechanism was implemented in the frontend. Whenever the fused entropy of the uploaded physiological signal falls into the cluster identified as the “Not-Stable” state, the system generates an audible alert. This alert is intended to immediately notify the astronauts or monitoring personnel that they require attention or should take under observation.

## 3. Computational Experiments and Results

### 3.1. Evaluation of Distance Metrics

In our proposed D-DBSCAN algorithm we used several types of distance metrics such as Euclidean distance, Manhattan distance, Minkowski distance, Chebyshev distance, Squared Euclidean distance. We used to investigate all the distance for our proposed D-DBSCAN algorithm.

#### 3.1.1. Euclidean Result

Figure4 represents the D-DBSCAN packet number which is the 5 second time window vs Fused entropy plot for Baseline dataset where we used Euclidean distance formula.

**Figure 4:**
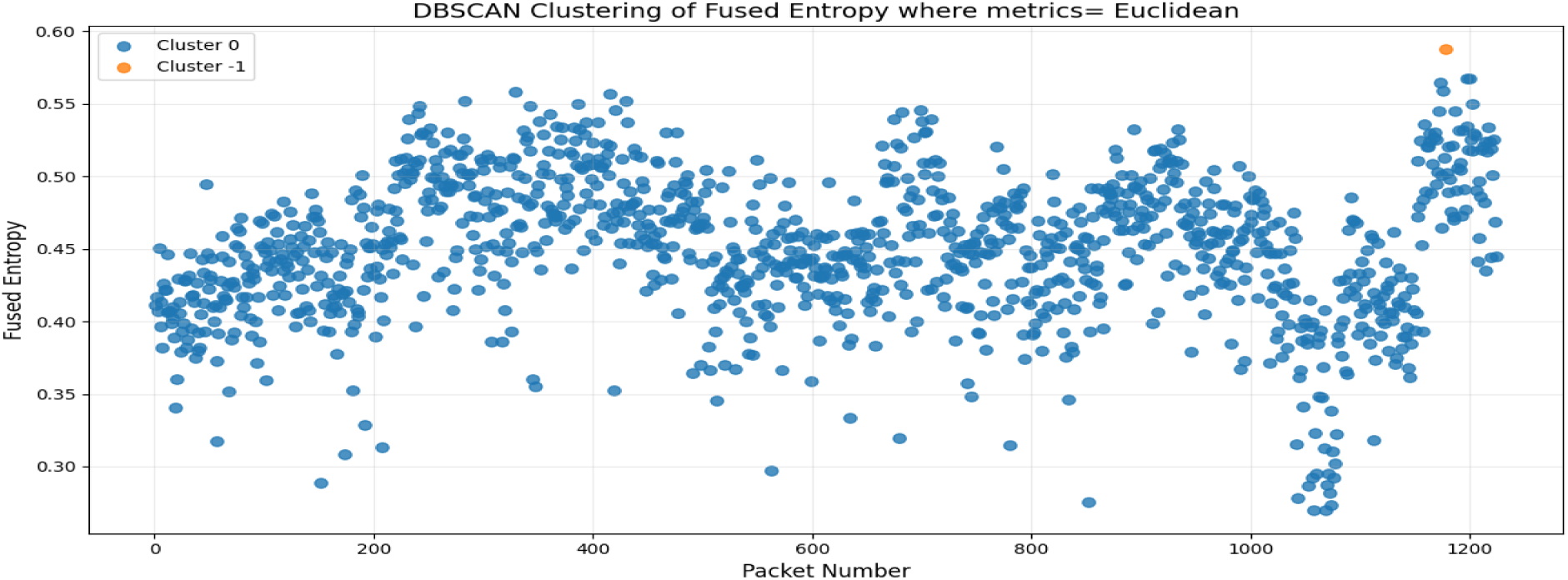
Using Euclidean distance D-DBSCAN Packet Number vs Fused Entropy Plot for Baseline dataset.

Using nearest – neighbor algorithm we found the min-sample value where we used distance metrics Euclidean. The algorithm calculates all the distances and takes the nearest kth distance for the next core point. The above graph Figure5 describes the based on the kth value there is an EPS value where x axis represents the sorted distance and y axis represents *K^t^*^ℎ^ nearest neighbor distance. The elbow curve is the point where it indicates the EPS value corresponding its *k^t^*^ℎ^ value.

**Figure 5:**
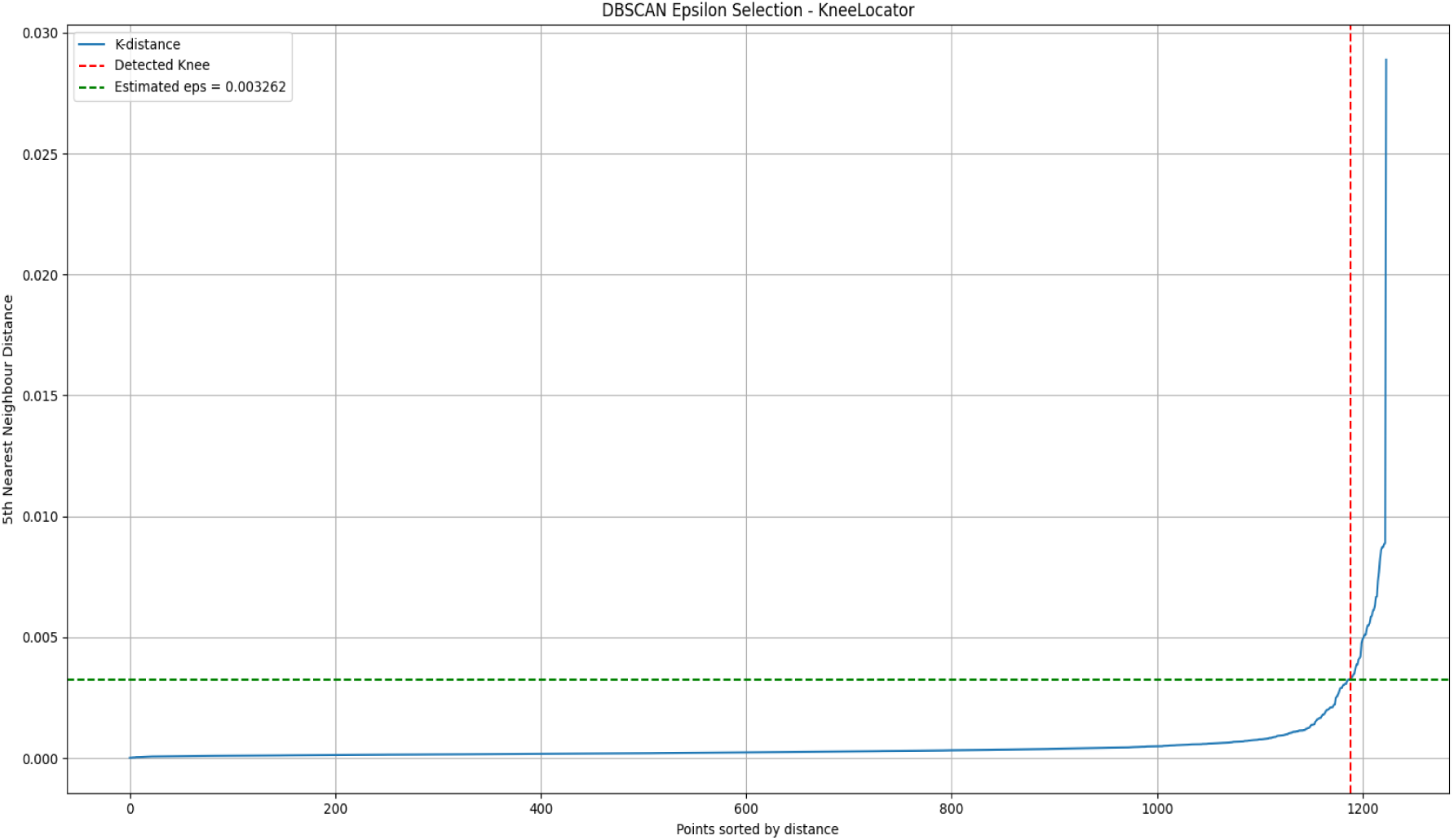
knee Graph for EPS Value Selector for Baseline dataset.

#### 3.1.2. Squared Euclidean Result

Similarly, we estimated the clusters using Squared Euclidean distance which presents in the above figure6 where same dataset was used.

**Figure 6:**
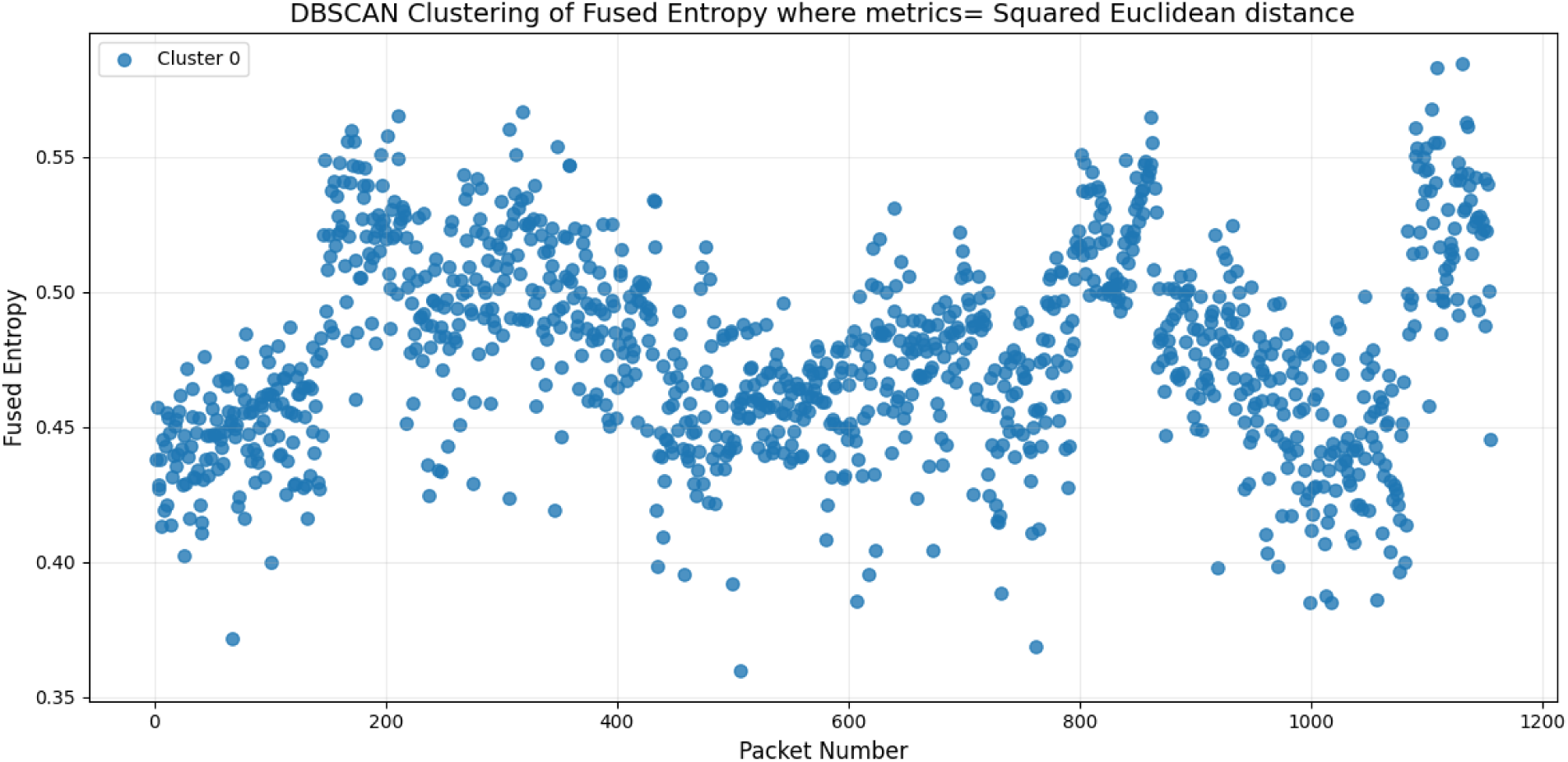
Using Squared Euclidean Distance D-DBSCAN packet number vs Fused Entropy Plot for Baseline Dataset.

#### 3.1.3. Comparative Study Between Euclidean, Squared Euclidean and other Distance Metrics

We compared the EPS results on different distance formula which described in the Table 3 where Baseline and combined dataset is used.

### 3.2. Comparative Evaluation of Clustering Techniques

We used two clustering algorithms for our proposed system. K-Means clustering, Traditional DBSCAN and Dynamic DBSCAN was tested on same dataset for the computational experiment.

For classification evaluation first, Traditional K-means clustering was used on Baseline dataset where we got two centroid values like 0.4079 and 0.4845 which is described in the above figure7. According to the traditional K-means clustering algorithm they divide the datapoints based on the mean value and create a boundary point.

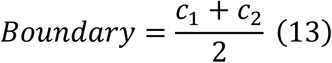

**Figure 7:**
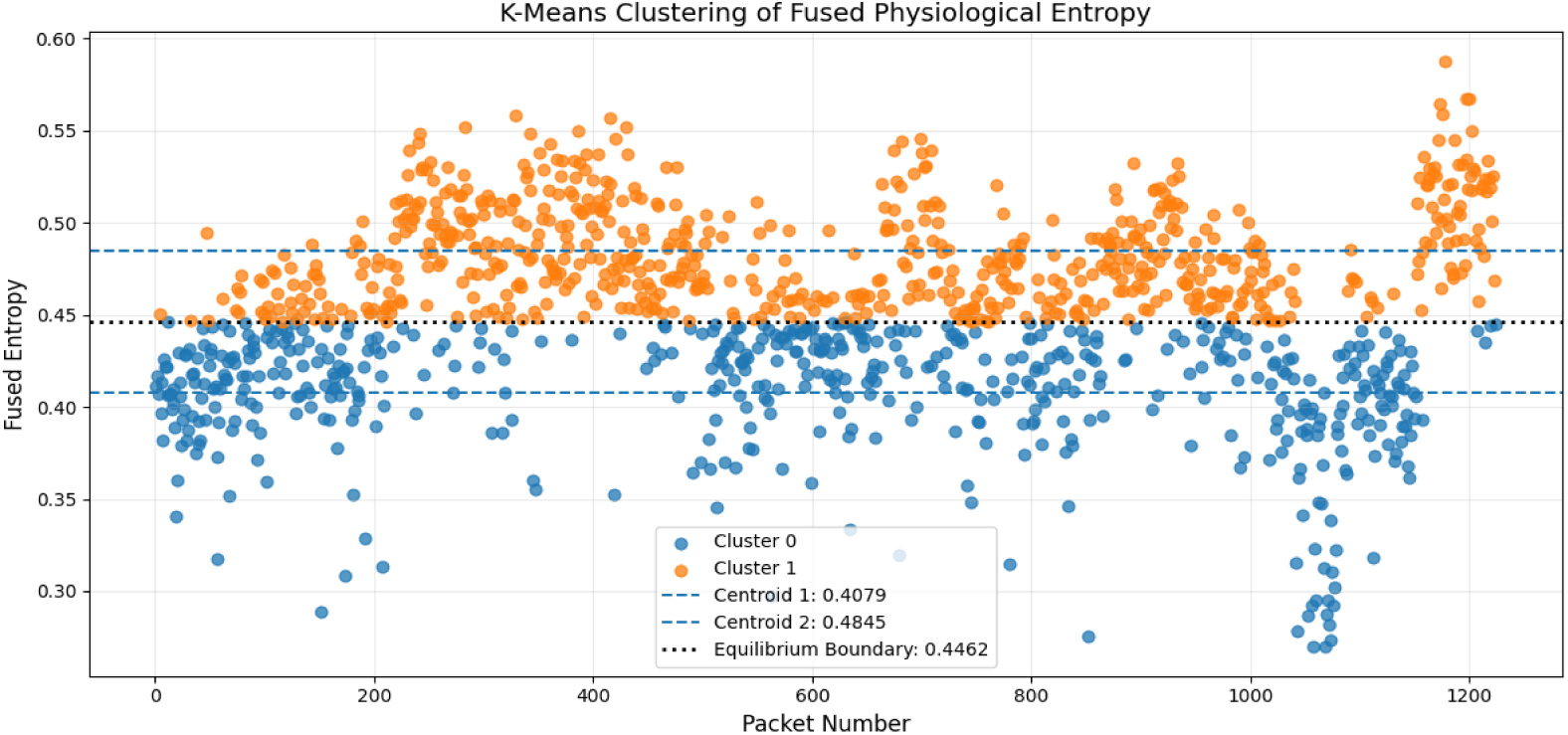
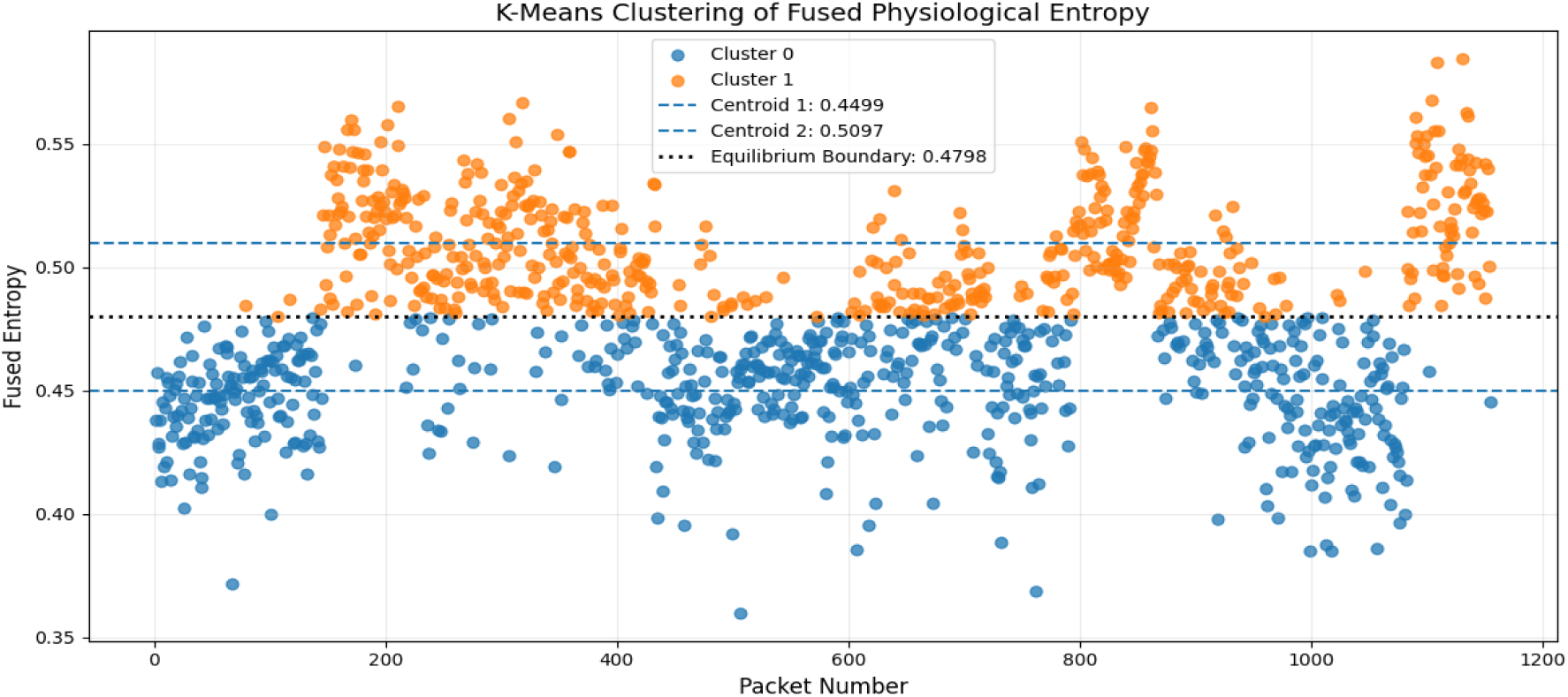
K Means clustering Algorithm on Baseline data, Combined data (Baseline+CA+DA+SS) where Equilibrium Boundaries are 0.4462, 0.4798 respectively.

From the given figure7 we calculated the equilibrium boundary from the Equation 13. Using this equilibrium boundary value, we consider the above of 0.4462 is “Not Stable” and down of 0.4462 is “Stable”. Similarly, for Combined dataset it gave two centroid values like 0.4499 and 0.5097, and the boundary value is 0.4798.

On other hand, the traditional DBSCAN also used to create the clusters for the same datasets. In the traditional approach we consider scikit-learn default min-sample value 5 and select a random EPS value between 0,1. Like K Means Algorithm Traditional DBSCAN is used on Baseline and Combined dataset which present in the above figure8. For each case we consider Euclidean distance.

**Figure 8.**
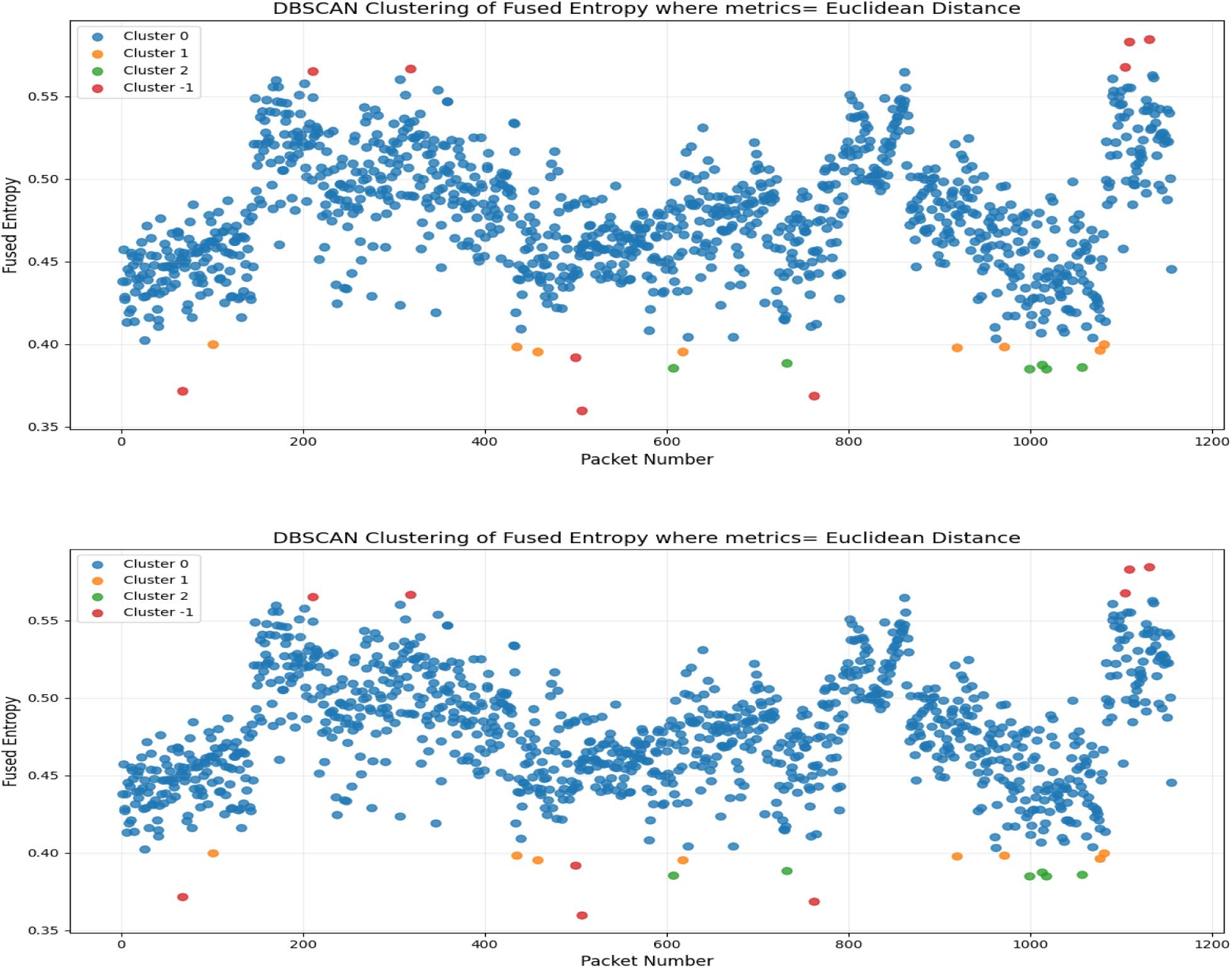
: Traditional DBSCAN Result for Baseline and Combined Dataset where min-sample default value= 5 and EPS value= random value [0,1].

The last our proposed Dynamic DBSCAN algorithm also used on the similar Baseline and Combined dataset. For Baseline dataset, using our proposed algorithm pipeline when min-sample value= 14 and EPS= 0.016016, its convergence and gave one cluster with noise which represent in the Figure9. Similar way, the combined dataset convergence when min-sample value= 22 and EPS value= 0.004372 which represents in the Figure10.

**Figure 9:**
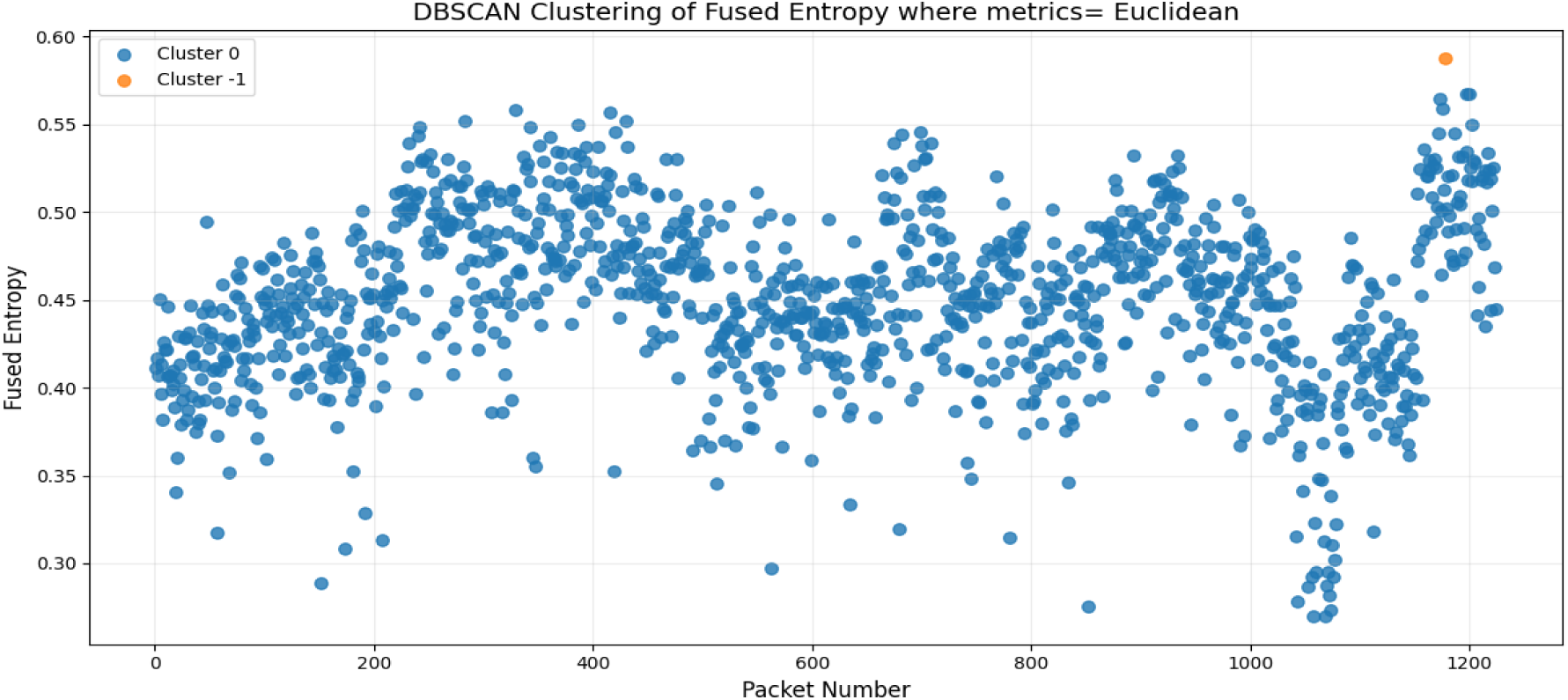
DDBSCAN Result for Baseline Dataset.

### 3.3. Dynamic DBSCAN Parameter Convergence

Our proposed algorithm 2.5.2 is an iterative approach where we took min-sample and corresponding their EPS till the previous EPS value, cluster number and the current EPS value, cluster number will be equal i.e. the difference is equal to 0.

If we see the above figure_ carefully which is the convergence graph of Baseline dataset, we noticed 14 is the min-sample where the DDBSCAN algorithm is convergence.

Similarly, For combined dataset the convergence graph is showed in the figure_. The point where its convergence, the corresponding EPS is the optimal value.

## 4. Discussion

### 4.1. Selection of Distance Metric

According to our computational experiment and Table 3 we observed that for Euclidean and Squared Euclidean distance the EPS value is different but other distance metric estimated same EPS value like Euclidean.

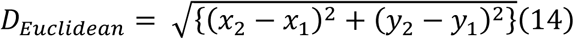

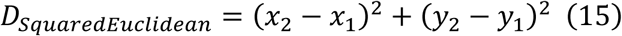

For 2D point The Euclidean and Squared Euclidean formula is given in the equation 14, 15. If we carefully notice both Equation 14, 15, there is a difference of only squared root. Therefore, the distance value depends on the EPS value. Now our training dataset’s value (for both Baseline and combined Dataset) presents between 0 and 1. Smaller EPS value for squared Euclidean distance, becomes more smaller for the square every time.

Example - suppose *x*_1_= 0.0015, *x*_2_=0.05 and *y*_1_= 0.0015, *y*_2_= 0.05

Then according to Squared Euclidean Distance: *D_squaredeuclidean_* = (0.05 − 0.0015)^2^ + (0.05 − 0.0015)^2^ **=** 0.0047045.

Again, according to Euclidean distance:

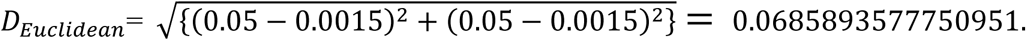

So, for each case *D_squaredeuclidean_*< *D_Euclidean_*. For that reason, the EPS becomes more smaller in the squared Euclidean distance Now for smaller EPS number of cluster becomes increase. Due to instability, we consider Euclidean distance for our proposed system.

### 4.2. Comparative analysis of Clustering Techniques

For our proposed health monitoring system, we used some clustering techniques for the classification part. From 3.2 and Table 4 K-means algorithm estimate centroid points for both Baseline and Combined dataset. This traditional unsupervised machine learning algorithm works on unlabeled dataset and finds out the center point of the data based on the given cluster of number(k). For our case we investigate the number of cluster value using Elbow method where we found k=2 is the optimal for both datasets. Though this approach gives a valid mathematical discussion that the estimated boundary value is the threshold value for the astronaut’s health state, but that is not scientifically accepted. Because for the medical unlabeled data we cannot depends on the mathematical hypothesis.

**Table 4:** Comparative Table of different Algorithm with different dataset.

| Algorithm Name | Equilibrium Boundary | EPS value | Min- Sample Value | Dataset Name |
|---|---|---|---|---|
| K Means Clustering | 0.4462 | NOT APPLICABLE | NOT APPLICABLE | BASELINE DATASET |
| Traditional DBSCAN | NOT APPLICABLE | 0.00015 | 5 |  |
| Dynamic DBSCAN | NOT APPLICABLE | 0.016016 | 14 |  |
| Algorithm Name | Equilibrium Boundary | EPS value | Min- Sample Value | Dataset Name |
| K Means Clustering | 0.4798 | NOT APPLICABLE | NOT APPLICABLE | Combined Dataset (Baseline + CA+DA+SS) |
| Traditional DBSCAN | NOT APPLICABLE | 0.00015 | 5 |  |
| Dynamic DBSCAN | NOT APPLICABLE | 0.004372 | 14 |  |

On other hand, our proposed DDBSCAN checked the pattern of the data with noise percentage. We trained both the dataset (Baseline, Combined) using our proposed method where for Baseline data Figure_ describes cluster 0 are the group of astronauts who are not in observation state whose fused entropy value varies approximately 0.30 to 0.55. Again, for Combine dataset Figure_ where cluster 0 are the group of astronauts who are not in observation state whose fused entropy value varies approximately between 0.42 to 0.55. As combined dataset is the collection of Baseline, CA, DA, SS datapoints, the noise percentage is greater than Baseline dataset’s noise percentage. As baseline dataset is the group of such astronaut’s physiological data who have no work according to the cite2. So, we can consider them as a stable or not observing subjects and from our computational experiment we got some noise points which clearly explain that under stable subjects there are little group who are not healthy.

Now if we see the Figure 10, it trends the same pattern. Again, the Figure13 clearly shows the percentage in the combined dataset’s Cluster 0 trend is like the Baseline dataset’s cluster 0.

**Figure 10:**
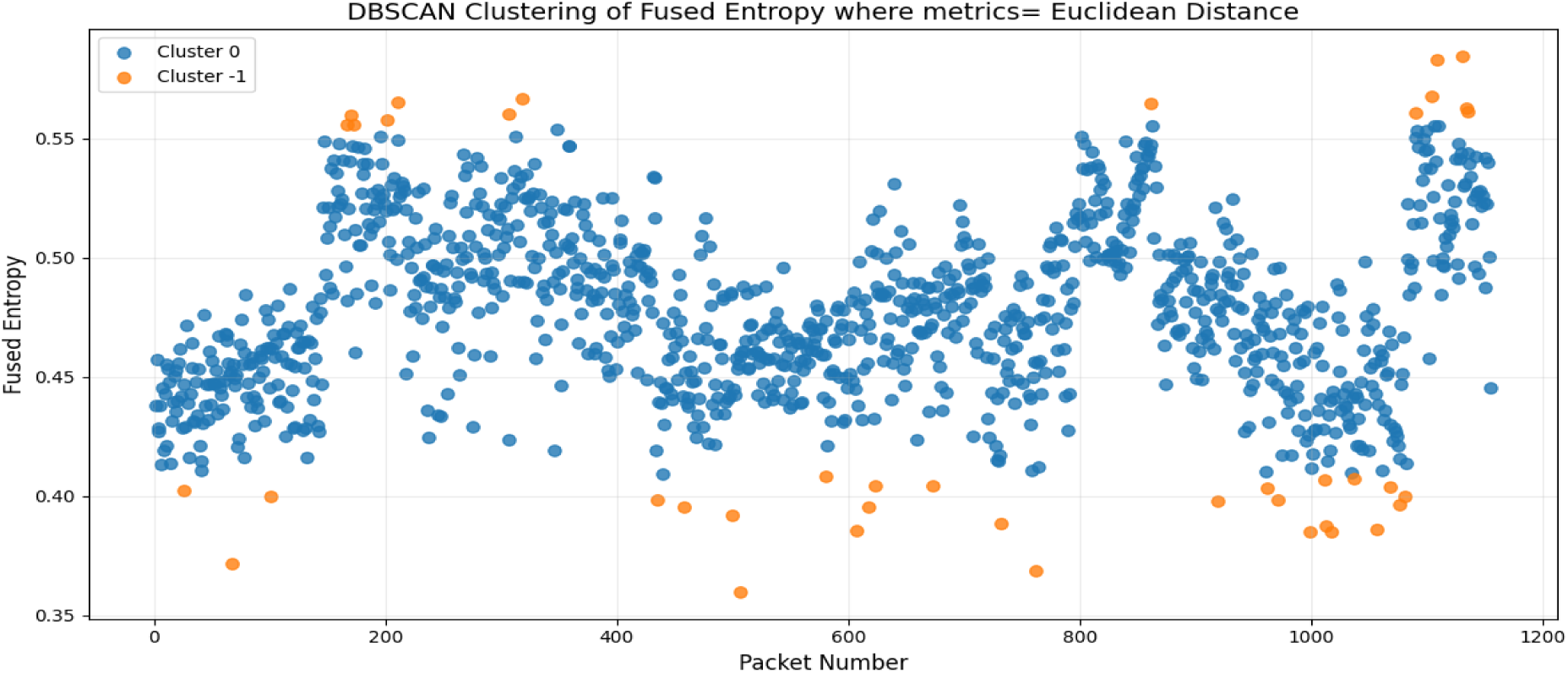
DDBSCAN result for combined dataset.

**Figure 11:**
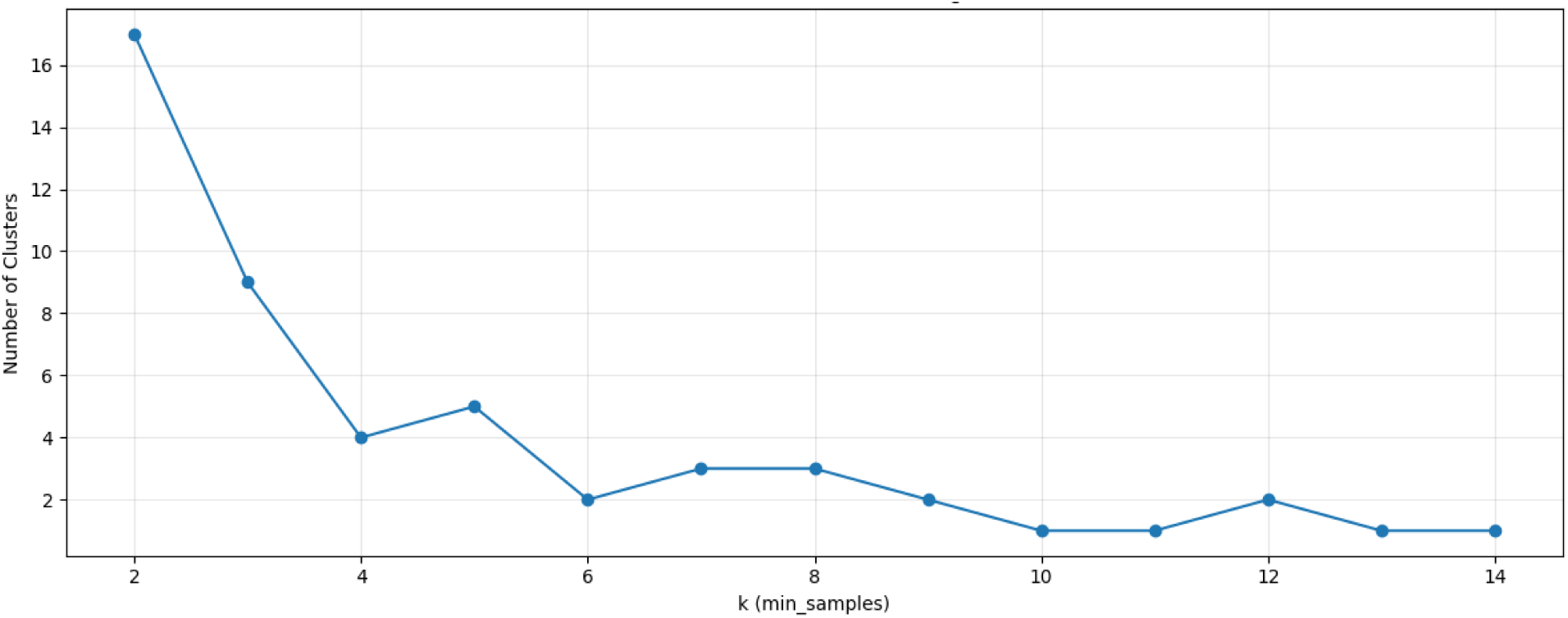
Dynamic DBSCAN Convergence graph for Baseline Dataset.

**Figure 12:**
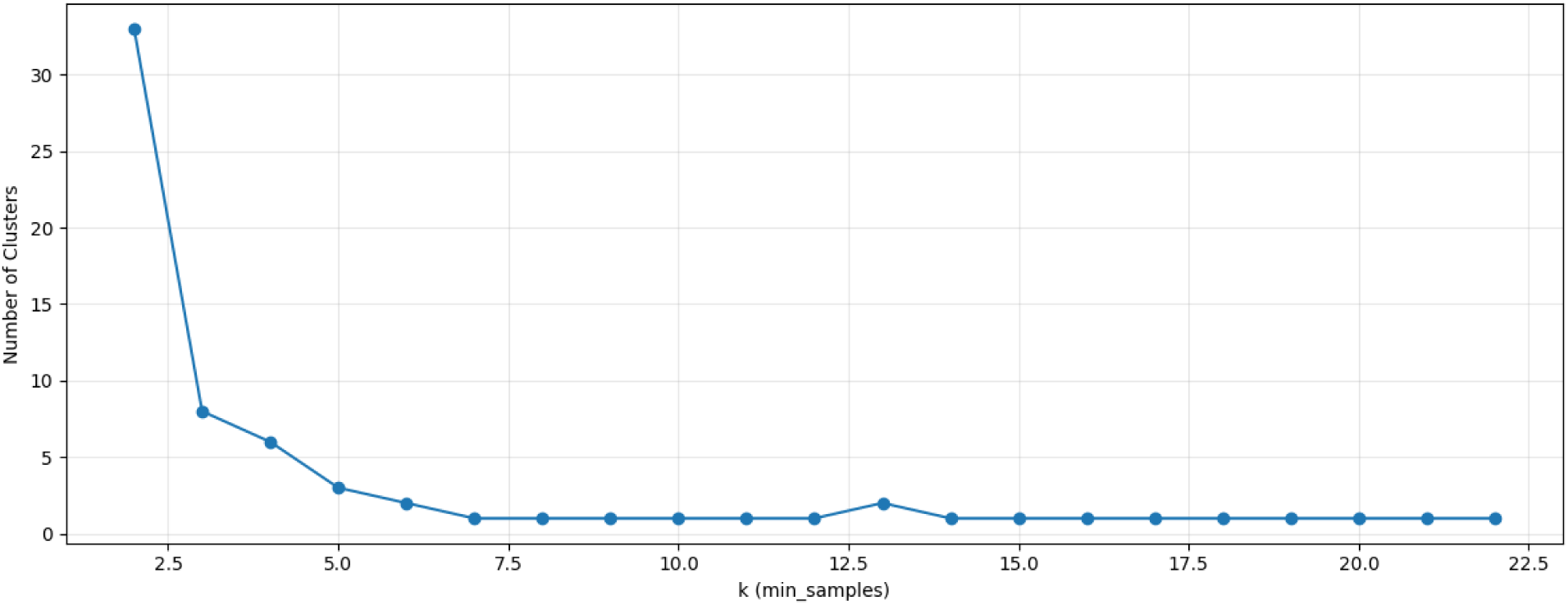
Dynamic DBSCAN Convergence graph for Combined Dataset.

**Figure 13:**
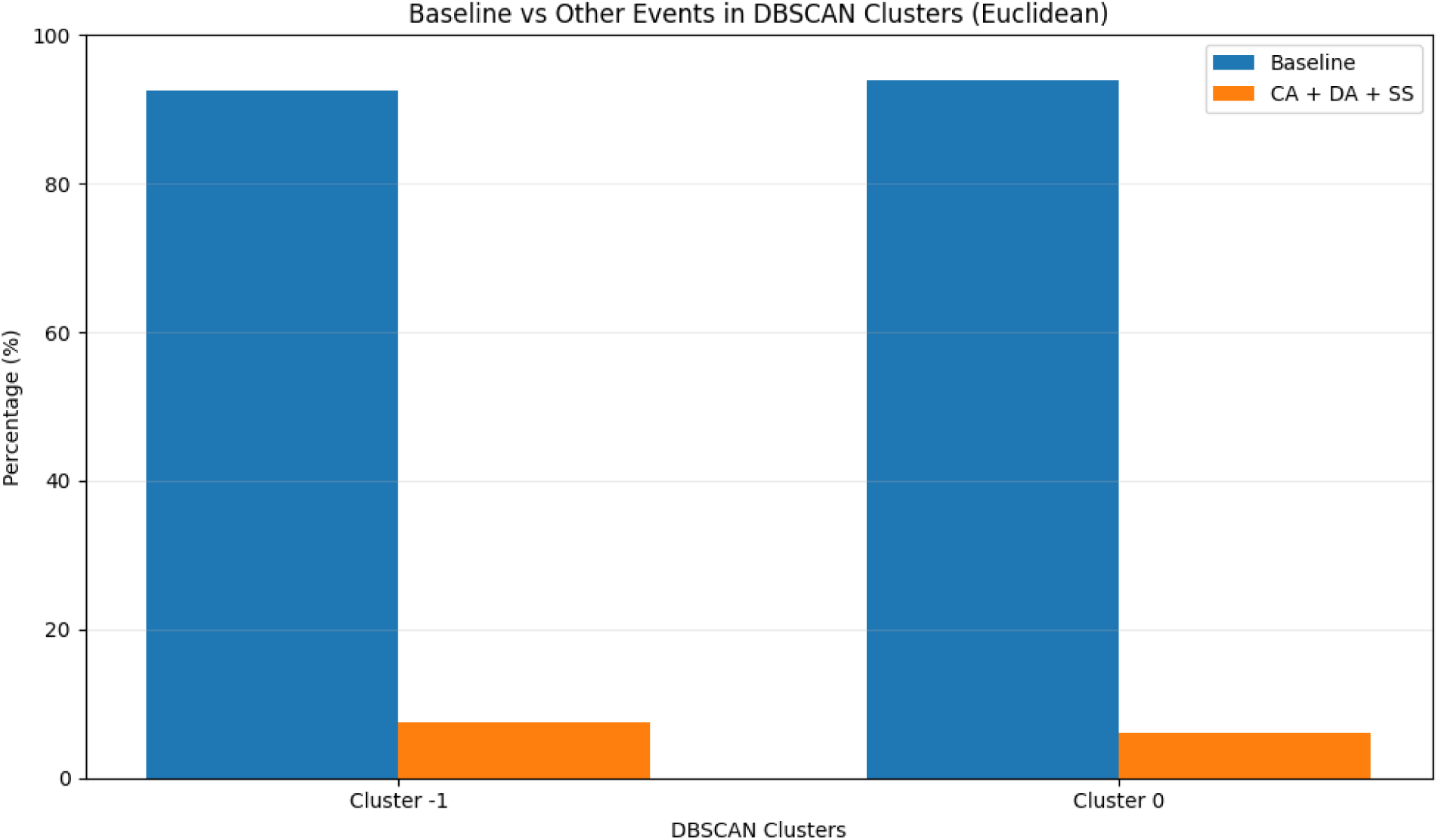
Combined dataset Baseline percentage and CA, DA, SS percentage.

This mathematical result is quite valid than K means algorithm because it does not follow the pattern and maintain the statistical physiological hypothesis.

### 4.3. Limitation

Our proposed continuous health monitor system for Astronauts gives results based on the mathematical interpretation but we have no valid label data which gives a pure justification when the physiological signal’s entropy changes. For the lack of label data, we consider clustering techniques to create two groups where one group consider as “STABLE” another one consider as “NOT Stable”. Although there are no biological aspects to say one Astronaut is purely STABLE or NOT without medical prove. For that reason, we consider the output of our proposed system as observing state.

## 5. Conclusion

Our proposed system classified the astronaut’s health condition using continuous monitoring the physiological signals of the astronauts and alert via alarm sound. It is very useful for the space mission for continuous monitoring astronauts physiological signal for observing they are fit or not. The property of our proposed initial prototype is web-based application which generates alert sound based on the CSV format physiological inputs.

Currently our initial prototype is not connected with hardware system which collects real time data from the subjects. In future we integrate our system with real time hardware system which collects every 5 second real time physiological signal. Huge amount of physiological label data helps us to solve the physiological limitation. Future research should focus on to analysis the physiological limitation which will possible when we will test on real human or collecting huge amount of label data.

